# Optimal control for modeling biological regulation in soil and plant systems

**DOI:** 10.64898/2026.12.07.771466

**Authors:** Arjun Chakrawal, Erik Schwarz, Maruti Kumar Mudunuru, Viktor Leek, Tino Colombi

## Abstract

Soil biogeochemical processes, from organic matter decomposition to nutrient supply for plant growth, depend on how microorganisms and plants regulate resource use, yet process-based models seldom represent why that regulation takes the form it does. Most models prescribe it through fixed rates, parameters, and allocation rules, which embed implicit assumptions about biological regulation. These assumptions become consequential as models are used to project responses to conditions outside those used to estimate their parameters. Here we argue that optimal control offers a complementary approach, in which time-varying regulation is derived from resource balances, physiological trade-offs, and an explicit hypothesis about biological performance, particularly where present activity alters the resources available for later growth or survival. We describe the components of an optimal-control problem and use published studies of microbial uptake, ligninolytic activity, and belowground plant carbon allocation to illustrate the strategies it can derive, without treating computed optima as evidence that organisms behave optimally. To support wider use, we introduce eco_opt, an open-source Python package we developed for formulating and solving such problems within process-based models. We also examine what the optimal strategies derived from process-based models can and cannot reveal about biological regulation, how they can be carried into larger models, and how they can be evaluated against observations. By moving from prescribing how fast organisms act to explaining why their regulation takes the form it does, optimal control would allow researchers to ask how that regulation, and the decomposition and nutrient fluxes it governs, would change as temperature, moisture, nutrient supply, and land use alter the trade-offs that shape it.

**Highlights:**

- Optimal control can explain how soil organisms regulate resource use over time
- Regulation of resource use follows from trade-offs and a performance hypothesis
- Microbial uptake, ligninolysis, and belowground C allocation illustrate the approach
- We discuss how optimal strategies can be tested and used in larger soil models
- We introduce eco_opt, an open-source Python tool for optimal control in soil models

## 1. Introduction

Organic matter decomposition and nutrient cycling in soils depend on how organisms regulate their activity in response to resource availability and environmental conditions. Microorganisms adjust resource acquisition and allocation among growth, maintenance, and extracellular functions, while plants distribute assimilated carbon (C) among tissues and belowground processes that support nutrient acquisition. These responses influence organic matter inputs, decomposition, nutrient mineralization, and the turnover of soil organic matter (Allison et al., 2011; Fisher et al., 2010; Kuzyakov and Xu, 2013; Drake et al., 2011; Raza et al., 2025). Organisms also change the conditions to which they respond: their activity depletes some resources, makes others accessible, and alters competition for nutrients (Fontaine et al., 2003; Kuzyakov, 2010). Understanding this coupling between biological regulation and resource dynamics is therefore a recurring challenge in soils.

Soil biogeochemical models must specify how fast organisms use resources, how biological activity changes as edaphic conditions evolve, and how resources are divided among competing functions. Modelers express these choices as kinetic relationships, process parameters, and allocation rules that determine how decomposition, nutrient acquisition, and growth are represented (Wutzler et al., 2017; Smith and Wan, 2019; Brzostek et al., 2014; Wieder et al., 2015; Abramoff et al., 2022; Schimel, 2023). Their formulation may draw on empirical observations, physiological mechanisms, or hypotheses about the advantages of alternative strategies. Optimality approaches formalize hypotheses about the advantages of alternative strategies by identifying a measure of biological performance or ecological fitness and asking which strategy performs best under specified constraints (Harrison et al., 2021; Schwarz et al., 2025; Ågren and Franklin, 2003; Franklin et al., 2011; Mäkelä et al., 2008; Schymanski et al., 2009). In soil biology, optimality approaches have, for instance, been used to examine how investment in resource acquisition and enzyme production balances the resources required for these activities against their contribution to growth (e.g., Calabrese et al., 2022; Moorhead et al., 2012; Schwarz et al., 2026). These approaches make the biological assumptions about regulation explicit and allow their consequences to be examined within the model.

The costs and benefits of biological investment also depend on when they occur. Resources allocated to growth, resource acquisition, storage, or stress tolerance affect both current activity and the capacity to survive and grow under subsequent conditions. During soil drying, for example, allocation to osmotic protection can sustain activity at a cost to growth, whereas dormancy offers an alternative strategy for surviving unfavorable conditions (Manzoni et al., 2014; Schimel et al., 2007; Allison and Goulden, 2017). Previous exposure to drying and rewetting can also alter microbial community responses, demonstrating that present activity depends on environmental history (Evans and Wallenstein, 2014; Hawkes and Keitt, 2015). Intermittent resource supply creates a related trade-off. The advantage of rapid microbial growth during resource abundance depends partly on survival during the periods of scarcity that follow (Niimi et al., 2026). These examples raise the question of which temporal pattern of resource allocation is advantageous when its immediate benefits and subsequent consequences differ. From an eco-evolutionary perspective, the relevant hypothesis concerns the advantage of an allocation strategy over the sequence of conditions organisms experience. Addressing this question requires a framework that links adjustable biological activity to its consequences through time.

Optimal control offers a way to derive resource-use strategies from explicit hypotheses about biological performance. Within a model of soil biological processes, selected rates or allocation fractions are allowed to vary through time, and their trajectories are determined by optimizing a stated performance criterion subject to resource balances and physiological constraints (Lenhart and Workman, 2007). The framework has a long history in engineering, including trajectory planning and the operation of dynamic systems (Betts, 2010; Kelly, 2017). Biological applications include cellular resource allocation, regulation of metabolic pathways, and the timing of plant growth and reproduction (Giordano et al., 2016; Tsiantis and Banga, 2020; Cohen, 1971; Iwasa and Roughgarden, 1984; Yegorov et al., 2019). Dynamic optimization has explained the sequential activation of enzymes in metabolic pathways, and the predicted activation strategies were supported by analyses of metabolic pathways in several hundred prokaryotes (Oyarzún et al., 2009; Bartl et al., 2013; Ewald et al., 2017). McMorris and Ledder (2025) extended optimal-control models of root–shoot allocation in annual plants to the joint allocation of carbohydrates and mineral nutrients. In plant ecophysiology, Manzoni et al. (2013) accounted for soil-moisture dynamics during a dry-down when optimizing stomatal conductance, which linked temporal variation in the marginal water-use efficiency to plant water-use strategies. In soil organic matter modeling, Schwarz et al. (2025) placed optimization over time alongside instantaneous and equilibrium approaches. Optimal control is particularly relevant when strategies change on a timescale similar to that of the environmental conditions that they affect and to which they respond, for example when present activity has consequences for later resource availability that need to be included in the assessment of a strategy.

For soil and plant modelers, optimal control offers an alternative basis for representing how biological activity responds to changing resource availability. Many current models represent such responses with fixed parameters or prescribed functions. Litter decomposition models commonly hold the ligninolytic oxidation rate constant (Adair et al., 2008; Manzoni et al., 2012), microbial-explicit models often describe C-use efficiency and enzyme production through fixed parameters or empirical response functions (Wieder et al., 2015; Schwarz et al., 2026), and plant–soil models commonly prescribe C allocation to nitrogen (N) acquisition (Fisher et al., 2010). Optimal control allows such quantities to vary through time as controls whose trajectories follow from a stated performance criterion. The formulation permits researchers to examine the consequences of a proposed performance criterion and derive the resource-use strategies consistent with that criterion under specified physiological constraints. The interpretation depends on what organisms are assumed to adjust, whose performance is represented, and over what period it is evaluated. Maximizing cumulative microbial growth, for example, expresses a different hypothesis from maximizing instantaneous microbial growth, and a community-level objective requires justification where organisms interact and have competing interests (Allison, 2005; Noë and Kiers, 2018; Schwarz et al., 2026). Optimal control therefore provides a way to examine these biological hypotheses, with conclusions conditional on the chosen objective and process model (Schwarz et al., 2025; Ledder and Manzoni, 2024).

In this Perspective, we advocate wider use of optimal control theory to examine biological regulation and resource use in soil and plant–soil systems. We consider published studies of microbial substrate uptake (Manzoni et al., 2023), ligninolytic activity during litter decomposition (Chakrawal et al., 2024), and belowground plant C allocation and partitioning to enable N acquisition (Chakrawal et al., 2026b). These selected applications provide concrete settings in which to examine how optimality hypotheses are formulated, how physiological trade-offs and resource dynamics shape the resulting strategies, and which assumptions govern their interpretation. We discuss the circumstances in which the approach is informative and the challenges of extending its use in soil biology. To support practical application, we introduce eco_opt, an open-source Python tool we developed for formulating and numerically solving optimal-control problems. We implemented the three published models in the tool and benchmarked the numerical solution for microbial uptake against the published analytical solution. We argue that asking when and why a strategy is advantageous should become a routine part of modeling soil biological processes.

## 2. Formulating optimal-control problems in soil and plant models

Within a process-based model, asking when a resource-use strategy is advantageous requires specifying what organisms are assumed to adjust, how those adjustments affect and interact with the system, and how performance is evaluated over time. The process equations link biological activity to changes in biomass and resource availability. Formulating an optimal-control problem then involves identifying the controls (the quantities allowed to vary through time), specifying a performance criterion and constraints, and defining the

period over which performance is assessed (Fig. 1). These five components make the biological hypothesis mathematically explicit. We introduce the formulation and its optimality conditions before examining the published applications in Section 4.

**Figure 1:**
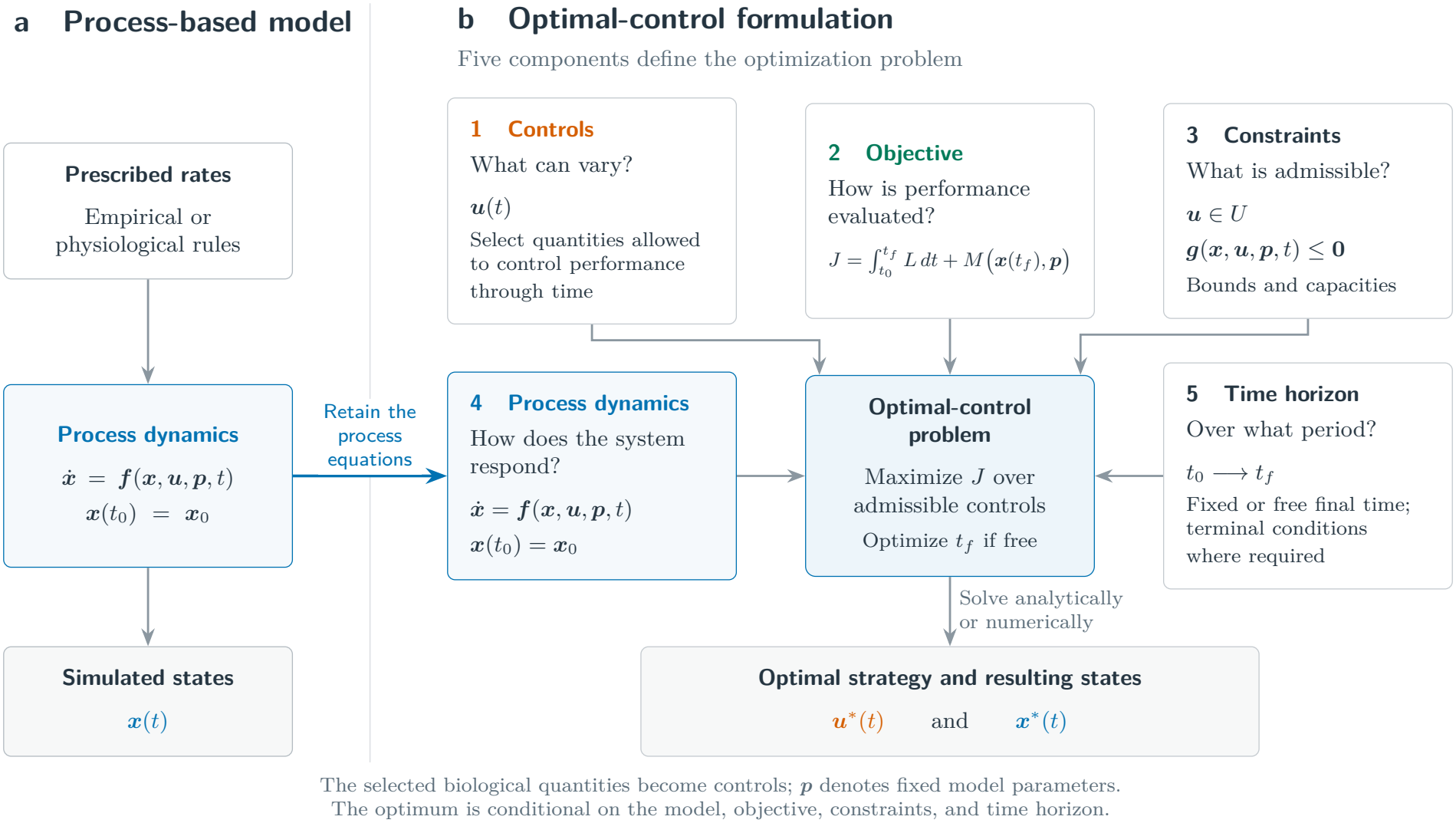
(a) A process-based model simulates states ***x***(*t*) using prescribed biological rates and fixed model parameters ***p***. (b) The process equations are retained while selected biological quantities become adjustable controls ***u***(*t*). Five components define the optimal-control problem: controls, an objective, constraints, process dynamics, and a time horizon. The objective *J* combines a rate *L*(***x****, **u**, **p**, t*), accumulated over the period, and a term *M* (***x***(*t_f_* )*, **p***) that depends on the final states. Solving the problem gives an optimal control trajectory ***u****^∗^*(*t*) and the resulting states ***x****^∗^*(*t*); the final time *t_f_* is also optimized when free. The solution is conditional on the specified model and optimality hypothesis. Physiological constraints and trade-offs may need to be made explicit when previously prescribed quantities become controls.

The adjustable quantities are the *controls*, ***u***(*t*), which can represent resource uptake rates or allocation fractions. The *objective functional*, *J* , specifies how a strategy is evaluated, for example by cumulative microbial growth or final plant biomass. Constraints define admissible strategies, including bounds on controls and physiological capacities. The process dynamics describe the evolution of the *states*, ***x***(*t*), which can represent resource or biomass pools, with a vector of fixed model parameters ***p*** held constant during optimization. The time horizon specifies the period over which performance is assessed. Choosing these components states the optimality hypothesis, namely that the adjustable quantities are regulated in the way that maximizes the stated objective within the stated constraints. The solution shows what this hypothesis predicts. It does not establish that organisms achieve the corresponding optimum (Parker and Smith, 1990). These five components define a mathematical problem (Fig. 1b). The objective *J* can contain a rate *L* that is accumulated over the period, a term *M* that depends only on the states reached at the final time, or both. For example, *L* can be a growth rate and *M* a final biomass (Schaffer, 1983). The three applications in Section 4 use only the accumulated term. The problem is to select a control trajectory that maximizes

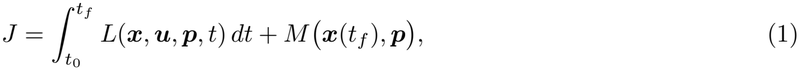

subject to the state dynamics and initial conditions,

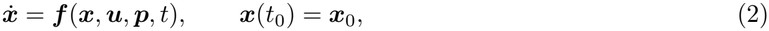

and constraints such as

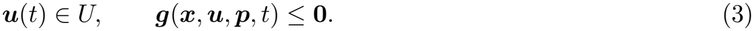

Here ***f*** (***x****, **u**, **p**, t*) contains the process rate equations, ***x***_0_ gives the states at the initial time *t*_0_, *U* is the admissible control set, and ***g*** represents additional path constraints, enforced throughout the trajectory. A path constraint can require, for example, that N uptake by plant roots does not exceed its physiological capacity or that a resource pool remains non-negative (Box 3). Terminal conditions are imposed separately where required. The final time *t_f_* may be prescribed, as for a growing period, or optimized subject to an endpoint such as substrate exhaustion.

The conditions that an optimal solution must satisfy help explain why the optimal strategy takes its form, and we use them for this purpose in Section 4. These necessary conditions can be expressed using the Hamiltonian,

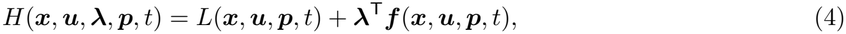

where ***λ***(*t*) is a vector of time-dependent Lagrange multipliers associated with the state equations, also called costates. The Hamiltonian adds to the immediate rate *L* the changes in the states caused by the current controls, each weighted by its costate. Setting its derivative with respect to the controls to zero therefore balances the immediate gain from a control against its effect on the states and, through them, on the objective over the remaining period. For a smooth problem in the normal formulation of Pontryagin’s maximum principle, an interior optimal solution satisfies

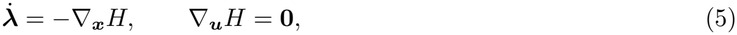

on intervals where additional path constraints are inactive (Pontryagin et al., 1962; Sussmann and Willems, 1997). These conditions link the time course of the controls to that of the states and multipliers. They are solved together with the process dynamics and the initial and terminal conditions, which depend on the specified endpoint and on whether the final time is fixed or free. The conditions are necessary but not sufficient for a maximum, and controls at their bounds or active path constraints require additional conditions (Kirk, 2004; Lenhart and Workman, 2007).

When the optimal value of the remaining objective is differentiable with respect to the state variables, the costates can be interpreted as shadow prices. They measure how a small change in a state changes that value after re-optimizing the subsequent trajectory (Dorfman, 1969). We use this interpretation and the term shadow price in the applications in Section 4.

For simple models, these equations can be solved analytically (Yegorov et al., 2019; Boumaza et al., 2021). Manzoni et al. (2023) provided a worked application to microbial substrate use, deriving the optimal uptake trajectory and duration from the growth objective and substrate balance; we revisit this application in Section 4.1. Numerical approaches allow more complex models to be considered (Biral et al., 2016; Sharp et al., 2021). They can solve the optimality equations directly, as described by Lenhart and Workman (2007), or approximate the state and control trajectories on a time grid and optimize them subject to the model equations and constraints through direct collocation, an approach that has increasingly been used for biological systems (Betts, 2010; Kelly, 2017; Rao, 2010).

## 3. The eco_opt package

We developed eco_opt, an open-source Python package, to help researchers express hypotheses about biological resource use as optimal-control problems within process-based models. Users specify the model equations, controls, objective, and constraints, and the package constructs and solves the numerical optimization problem, returning optimized controls and the resulting state trajectories. Its implementation follows the modeling approach of Yop (Leek, 2016) and uses CasADi and IPOPT for direct collocation and nonlinear optimization (Andersson et al., 2019; Wächter and Biegler, 2006).

Different scientific questions call for different formulations. Table A.1 in Appendix Appendix A connects such questions to formulations supported by eco_opt and illustrates their use through ecological applications and numerical examples. The package also supports problems divided into linked periods, termed phases, with different process equations or constraints in each period (Patterson and Rao, 2014). These periods are optimized jointly, and their transition times can also be determined by the optimization. A worked example in the documentation represents vegetative and reproductive growth as successive phases and determines the transition time that maximizes final reproductive biomass (Cohen, 1971). For single-phase problems, the package also returns estimates of the shadow prices introduced in Section 2 (Benson et al., 2006; Garg et al., 2010), which we use in the applications in Section 4. These estimates quantify how changes in resource pools affect the objective and help explain corresponding changes in optimal activity. The package documentation describes how to specify, solve, and inspect these problems, with worked examples that researchers can adapt to their own models. We implemented the published models considered in Section 4 as worked examples in eco_opt. For the microbial uptake application, we benchmarked the numerical results against the previously published analytical solution. Numerical solutions of nonlinear problems may be local optima; convergence and constraint satisfaction require verification (Tsiantis et al., 2018).

The numerical illustrations were generated from the cited process models with Python scripts available in the eco_opt repository (see Data and code availability). The scripts compute trajectories from the model equations and render the resulting numerical output.

## 4. Optimal control of resource use in soil and plant systems

We draw on three published studies to examine how hypotheses about biological performance lead to particular resource-use strategies in soil and plant–soil systems. For each application, we consider the biological rationale for the objective, the trade-offs represented by the model, and which biological interactions account for the resulting strategy. We summarize the formulations in Boxes 1–3 using the five components introduced in Section 2, and Table A.2 lists the symbols and their units. Where useful, we also use shadow prices to interpret the changing costs and benefits of resource use.

### 4.1. Deriving microbial uptake kinetics from a growth objective

Microbial uptake kinetics describe how resource acquisition responds to substrate availability (Monod, 1949; Tang and Riley, 2019). Their formulation also raises a biological question about the balance between the efficiency of microbial growth and the loss of substrate to competing processes. The growth benefit of efficient but slow conversion depends on whether substrate remains available for later uptake. Rapid but inefficient acquisition can therefore be advantageous when the risk of substrate loss outweighs the benefit of greater conversion efficiency (Pfeiffer et al., 2001; Frank, 2010). In previous work, we addressed this question by deriving uptake kinetics from the hypothesis that microbes maximize cumulative growth during the consumption of a finite resource (Manzoni et al., 2023).

The model represents a trade-off between uptake and C-use efficiency (CUE) (Lipson et al., 2009), while substrate remaining outside the cells is exposed to losses through processes such as sorption, leaching, or consumption by competitors (Jones and Hodge, 1999; Tang and Riley, 2013) (Box 1; Fig. 2a). The analytical solution derived in that study predicted the optimal uptake rate to be high initially but to decline as substrate was consumed. The uptake law scaled with the square root of substrate concentration when maintenance respiration was negligible (Manzoni et al., 2023). Here, we reproduced numerically the previously published analytical trajectories of uptake, remaining substrate, and cumulative growth (Fig. 2b,c,f).

**Figure 2:**
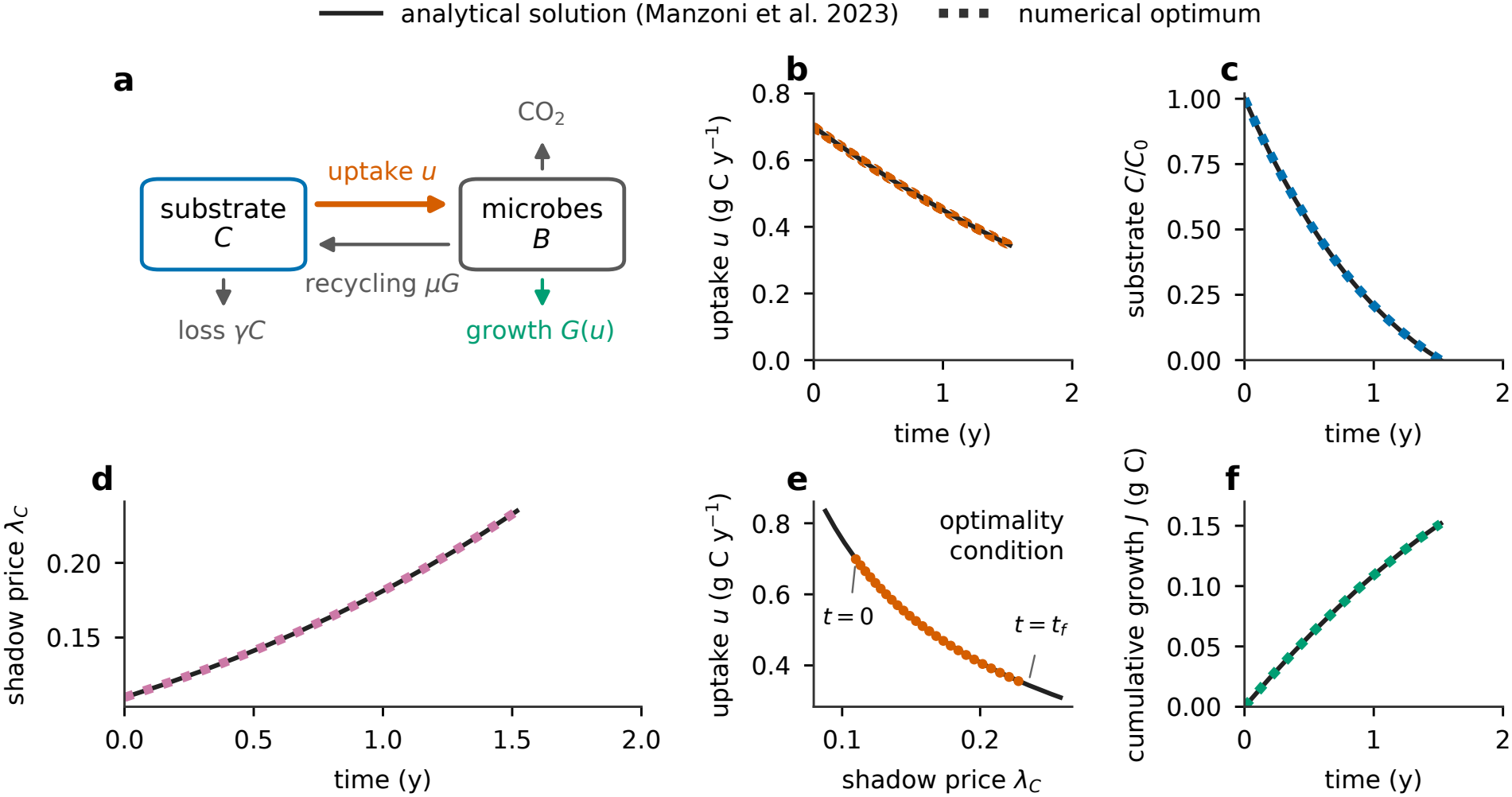
(a) Model structure. Temporal trajectories of (b) the optimal uptake rate, (c) remaining substrate relative to its initial amount, *C/C*_0_, and (d) substrate shadow price. In b–d and f, solid lines show analytical solutions and dotted lines show numerical results. (e) Uptake as a function of the shadow price. The solid curve gives the optimality relationship in Eq. (7); orange markers show sampled numerical results. (f) Temporal trajectory of cumulative growth. The uptake, substrate, and growth trajectories reproduce the previously published analytical solution (Manzoni et al., 2023). Parameter values are *C*_0_ = 1 g C, *γ* = 0.5 y^−1^, *β* = 0.5 g C y^−1^, *e*_max_ = 0.5, *r* = 0.1 g C y^−1^, and *µ* = 0.5.

Shadow prices help interpret how the risk of substrate loss changes the advantage of rapid acquisition relative to efficient growth. The substrate shadow price *λ_C_*(*t*) measures the contribution of an additional unit of substrate at time *t* to the remaining optimal microbial growth. Applying the first optimality condition in Eq. (5) to the model in Box 1 gives (Manzoni et al., 2023)

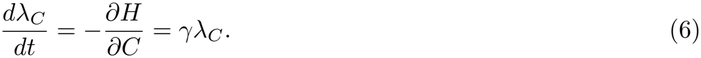

Together with the model’s boundary conditions, this equation determines how the contribution of an additional unit of substrate to remaining optimal microbial growth changes through time when substrate is lost at the rate constant *γ*.

To connect resource value to uptake, the control condition in Section 2 is evaluated using the same substrate balance. Additional uptake removes substrate directly, while growth returns a fraction *µ* through necromass recycling (Buckeridge et al., 2022), giving *∂Ċ*/*∂u* = *−*1 + *µG^′^*(*u*). The resulting condition is

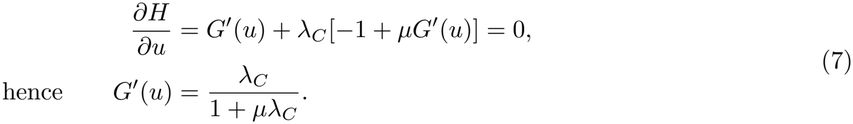

Here *G^′^*(*u*) is the additional microbial growth gained from a small increase in the substrate uptake rate. For the growth function in Box 1, this gain is *G^′^*(*u*) = *e*_max_*β*(*β* + *r*)*/*(*u* + *β*)^2^, and it declines as the uptake rate increases, reflecting the trade-off between uptake rate and growth efficiency. The optimality condition balances the immediate growth benefit and the value of recycled substrate against the value of substrate consumed.

As resource use proceeds, the shadow price rises (Fig. 2d). The shadow price is the additional cumulative growth that one more unit of substrate would provide if it were added at that time. It rises because substrate kept for later is exposed to losses, so a unit that is still available when the pool is small is worth more than one available at the start. Using substrate for fast but inefficient uptake thus becomes increasingly costly. Equation (7) then requires a larger marginal growth return from uptake, which is obtained at a lower uptake rate because growth has diminishing returns (Fig. 2e). The resulting decline in uptake places greater emphasis on efficient conversion of the remaining substrate. The kinetic response therefore depends on the processes controlling substrate retention as well as on microbial physiology.

We use this application to illustrate how microbial uptake kinetics can be derived from the interaction between physiological trade-offs and the persistence of extracellular resources. Optimal control connects these processes through a growth objective, providing a biologically motivated alternative to prescribing the dependence of uptake on substrate concentration (Manzoni and Porporato, 2009).

### 4.2. Deriving a dynamic representation of ligninolytic activity

Aromatic compounds such as lignin restrict the access of hydrolytic enzymes to non-aromatic C in plant litter (Austin and Ballaré, 2010; Talbot and Treseder, 2012). Their oxidative degradation releases this protected C, but the production of oxidative enzymes and hydrogen peroxide lowers microbial CUE (Moorhead et al., 2013; Chakrawal et al., 2026a). The return from oxidative investment therefore depends on both the amount of litter C remaining and its accessibility (Herman et al., 2008). Litter decomposition models typically prescribe the ligninolytic oxidation rate as a time-invariant parameter (Manzoni et al., 2021; Adair et al., 2008; Manzoni et al., 2012). In our previous work, we instead treated this rate, *v_O_*(*t*), as an adjustable quantity and derived its trajectory by maximizing cumulative microbial growth over a fixed decomposition period (Chakrawal et al., 2024). Here, we illustrate this formulation using the published model, in which oxidative activity can respond to changes in substrate availability and accessibility during decomposition (Box 2; Fig. 3a).

**Figure 3:**
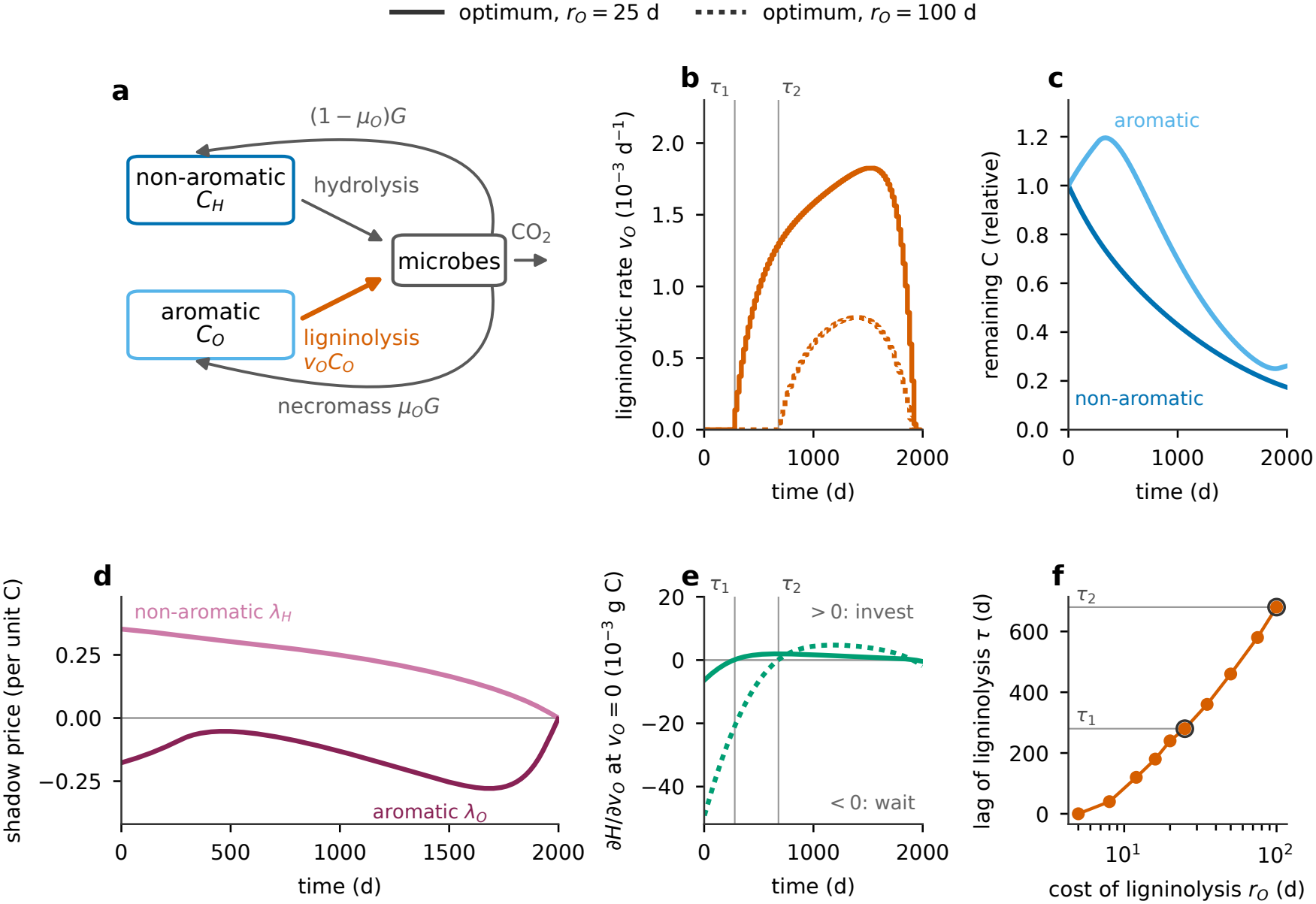
(a) Model structure. (b) Optimal ligninolytic oxidation rate. (c) Remaining non-aromatic and aromatic C relative to their initial amounts for *r_O_* = 25 d. (d) Pool shadow prices for the same scenario. (e) Marginal return from initiating ligninolysis, *∂H/∂v_O_* at *v_O_*= 0 (Eq. 8). In b and e, solid and dotted lines represent *r_O_* = 25 and 100 d, respectively. (f) Lag *τ* across costs *r_O_* = 5–100 d; outlined circles identify the scenarios in b and e. Thin gray lines mark their lags, *τ*_1_ and *τ*_2_. The lag is the first time activity exceeds 5% of its maximum. Trajectories are numerical solutions computed here for the published model of Chakrawal et al. (2024). Parameter values are *t_f_* = 2000 d, initial litter C = 0.5 g C with an aromatic fraction of 0.05, initial litter C:N = 50 (*e*_max_ = 0.307), *v_H_* = 0.0015 d^−1^, *µ_O_* = 0.1, *a* = 0.1537, and *v_O,_*_max_ = 0.1 d^−1^.

The optimal-control model of that study predicted an initial lag in ligninolytic activity, followed by an increase during the intermediate phase of decomposition and a subsequent decline as the litter pools were depleted (Chakrawal et al., 2024). The numerical trajectories shown here illustrate this temporal pattern (Fig. 3b). The lag reflects the period during which accessible non-aromatic C still supports growth and oxidative activity is not yet economic. In the model, the cost of oxidative activity is a reduced CUE on all C acquired, including C that hydrolytic enzymes can already access. As accessible C is consumed, the balance between this efficiency cost and the growth gained by removing aromatic protection changes. This shift is reflected in the marginal return from initiating ligninolysis, and investment is economic only when this return is positive (Fig. 3e). During the initial lag, aromatic C can accumulate through necromass recycling while non-aromatic C is consumed (Fig. 3c). Increasing the cost of ligninolysis further delays oxidative activity (Fig. 3f), illustrating how a physiological trade-off shapes the temporal representation of the process.

#### BOX 1 Microbial uptake of a finite substrate pulse

*Problem statement.* Determine the uptake strategy that maximizes cumulative microbial growth from a finite substrate pulse, accounting for substrate losses and the trade-off between uptake rate and efficiency.

##### Components of the optimal-control problem

*1 Controls.* The control is the substrate uptake rate *u*(*t*).

*2 Objective.* Maximize cumulative microbial growth over the period of substrate use, 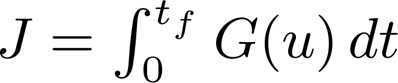.

*3 Constraints.* The numerical illustration uses 0 *≤ u ≤* 10 g C y*^−^*^1^ and 0 *≤ C ≤ C*_0_.

*4 Process dynamics.* Substrate C, *C*, is removed by uptake and by first-order losses at rate *γC*, where *γ* is the loss rate constant representing sorption, leaching, or consumption by competitors, and replenished by necromass recycling, a fraction *µ* of growth. Microbial biomass *B* is assumed to be at quasi-steady state, with mortality balancing growth:

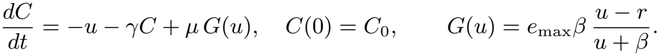

Here *e*_max_ is the maximum C-use efficiency, *β* the half-saturation constant, and *r* the uptake rate required for maintenance.

*5 Time horizon.* The final time *t_f_* is free. The optimal solution ends at resource exhaustion, *C*(*t_f_* ) = 0.

The shadow prices of the two litter pools show how retaining or removing aromatic C affects microbial growth over the remaining decomposition period (Fig. 3d). Here, *λ_H_* and *λ_O_* measure how an additional unit of non-aromatic and aromatic C, respectively, changes remaining optimal cumulative microbial growth. For the illustrated parameterization, the shadow price of non-aromatic C is positive and approaches zero at the end of the decomposition period, when little time remains to use additional substrate. In contrast, the shadow price of aromatic C is negative throughout decomposition, because at a given amount of non-aromatic C, additional aromatic C restricts access to the non-aromatic pool more than it contributes as a growth substrate. Removing aromatic C therefore increases subsequent growth, and ligninolysis becomes worthwhile once this benefit outweighs its efficiency cost.

The pool shadow prices also help explain when ligninolytic activity becomes favorable. Initiating oxidation changes current microbial growth and the amounts of non-aromatic and aromatic C available for subsequent growth. In the formulation of Section 2, these effects are combined in the derivative of the Hamiltonian with respect to the oxidation rate, evaluated at zero oxidative activity,

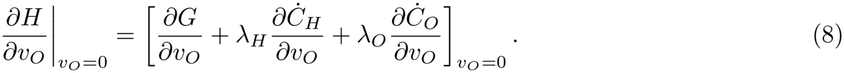

The first term represents the immediate change in growth, including both substrate acquisition and the reduction in CUE. The remaining terms account for changes in the two litter pools, weighted by their contributions to future optimal growth. Thus, *∂H/∂v_O_* at *v_O_* = 0 measures the marginal return from initiating ligninolysis, accounting for its immediate and subsequent consequences. When it is negative, a small increase in oxidative activity from zero would reduce cumulative growth, and delaying ligninolysis is favored. When it is positive, initiating activity becomes favorable (Fig. 3e). The transition explains the initial lag in the optimal trajectory (Fig. 3b).

We use this application to illustrate how changes in litter chemistry and accessibility can be translated into a dynamic representation of decomposition activity. In an evaluation against more than 200 litter decomposition datasets, the optimal-control model fitted the data as well as a model with time-invariant parameters while requiring fewer parameters (Chakrawal et al., 2024). Optimal control also provides a basis for deriving the trajectory of *v_O_*(*t*) from the changing growth costs and benefits of accessing protected C, without prescribing that trajectory in advance.

#### BOX 2 Ligninolytic oxidation of decomposing litter

*Problem statement.* Determine the timing and magnitude of ligninolytic oxidation that maximize cumulative microbial growth over a fixed decomposition period, given its physiological cost and its effect on substrate accessibility.

##### Components of the optimal-control problem

*1 Controls.* The control is the ligninolytic oxidation rate *v_O_* (*t*).

*2 Objective.* Maximize cumulative microbial growth, 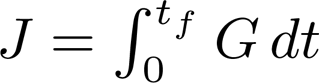.

*3 Constraints.* Oxidative activity is bounded by 0 *≤ v_O_ ≤ v_O,_*_max_.

*4 Process dynamics.* Litter C is divided into non-aromatic (*C_H_* ) and aromatic (*C_O_* ) pools. The aromatic fraction *l* = *C_O_/*(*C_H_* + *C_O_* ) reduces non-aromatic C accessibility through *p*(*l*) = exp[*−*(*l/a*)^2^], where *a* sets the strength of protection. Hydrolytic (rate constant *v_H_* ) and ligninolytic C acquisition proceed at rates *v_H_C_H_p*(*l*) and *v_O_C_O_* . Ligninolysis lowers C-use efficiency (CUE), CUE = *e*_max_ *− r_O_v_O_* , with maximum *e*_max_ and ligninolysis cost *r_O_* . A fraction *µ_O_* of growth returns to aromatic C as necromass and the remainder to non-aromatic C, giving

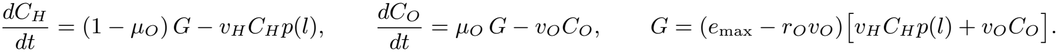

*5 Time horizon.* The decomposition period *t_f_* is fixed, with no prescribed terminal pool sizes.

### 4.3. Exploring carbon allocation strategies in a coupled plant–soil system

Under N limitation, plants can increase N acquisition by investing belowground C in root growth, which increases uptake capacity, or in root exudation, which supports microbial decomposition of soil organic matter and concomitant N mineralization (Ågren and Franklin, 2003; Drake et al., 2011; Yin et al., 2014). Both investments reduce the C immediately available for leaf growth (Shi et al., 2016; Perkowski et al., 2021). The return from exudation depends on the balance between N released from organic substrates and N retained in microbial biomass, and on subsequent plant uptake of mineral N (Chakrawal et al., 2026b; Drake et al., 2013; Mooshammer et al., 2014). Belowground allocation therefore links plant N foraging to microbial C and N requirements. Acquired N supports leaf growth and photosynthetic C assimilation, changing both plant N demand and the C available for later investment (Fig. 4a).

**Figure 4:**
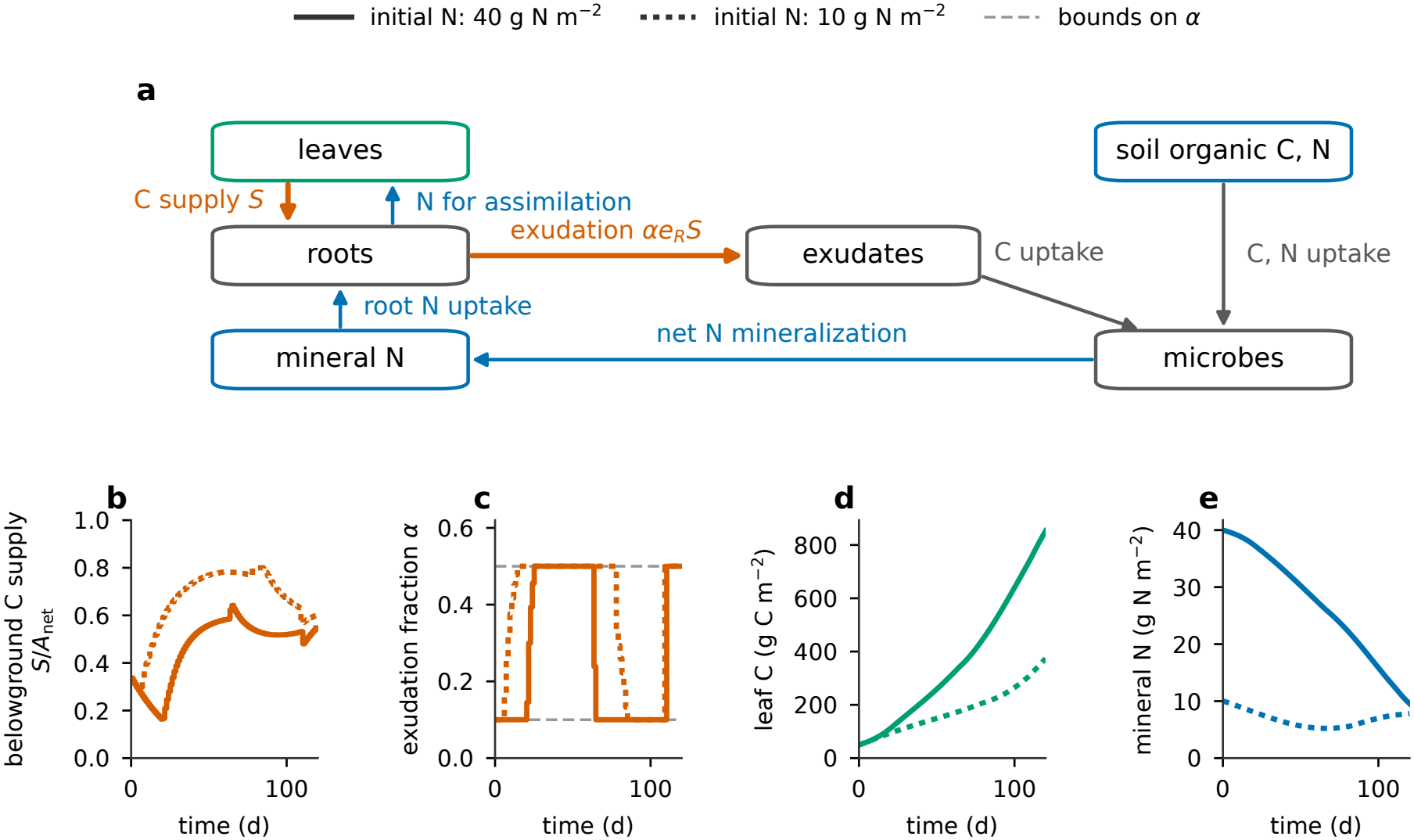
(a) Simplified process connections and the two allocation controls. Orange arrows indicate C allocation, blue arrows indicate N transfers, and gray arrows indicate microbial substrate use. (b) Belowground C supply as a fraction of net assimilation, *S/A*_net_. (c) Fraction of net belowground C supply released as exudates, *α*; gray lines indicate its bounds. (d) Leaf C stock, *C_L_*(*t*); its increase over the growing period equals cumulative leaf growth. (e) Mineral N stock. Solid and dotted trajectories represent initial mineral N stocks of 40 and 10 g N m^−2^, respectively. Trajectories are numerical solutions computed here; the model, parameter values, and other initial states follow Chakrawal et al. (2026b), and the initial mineral N stocks were chosen here for illustration.

Plant–soil models typically prescribe C allocation to these N-acquisition pathways (Fisher et al., 2010). In our previous work, we formulated belowground C allocation as an optimal-control problem within a coupled plant–microbial–soil model, in which belowground C supply and exudation were optimized jointly (Box 3) (Chakrawal et al., 2026b). This provided an exploratory approach for evaluating how coordinated belowground investments could support plant growth by matching N supply and uptake capacity to plant demand.

The optimal-control model of that study predicted substantial investment in exudation early in the growing period, followed by a shift toward root growth. Lower initial mineral N availability increased the fraction of assimilated C supplied below ground and the share released as exudates (Chakrawal et al., 2026b). Here, we use the trajectories in Fig. 4b,c to illustrate how these two decisions vary together under contrasting initial mineral N stocks. Because exudate production depends on both controls (Box 3), the exudation fraction must be interpreted alongside total belowground C supply. Leaf C accumulation connects these coordinated investments to the growth objective (Fig. 4d), and the mineral N stock shows the changing N availability to which they respond (Fig. 4e).

The changing allocation reflects the balance between microbial N release and the plant’s capacity to acquire that N. In that analysis, the initial emphasis on exudation reflected the limited uptake capacity of small root systems. The subsequent shift toward root growth coincided with increasing root N uptake, while reduced exudation did not decrease net microbial N mineralization. This response was interpreted as a declining benefit of further investment in microbial N release relative to increasing root uptake capacity (Chakrawal et al., 2026b). Root growth contributes to subsequent uptake capacity, while exudation affects the microbial processes supplying mineral N. Their growth benefits depend on how these processes develop together and when the acquired N becomes available to the plant.

This application illustrates how optimal control can examine when the growth benefits of alternative N-acquisition investments justify their C costs. The formulation evaluates these investments through their subsequent effects on N supply, uptake, and plant growth. It therefore provides a way to explore how belowground acclimation reflects interactions between plant physiology and soil biological processes. The allocation trajectories follow from this assessment of biological performance through time, without prescribing their temporal form a priori.

## 5. Opportunities for optimal control in soil and plant modeling

Wider use of optimal control in soil and plant models depends on how hypotheses about biological performance, or fitness proxies, are specified, how optimal solutions are carried into process models, and how optimality hypotheses are evaluated. We consider these requirements in turn.

### 5.1. Choosing the objective and the time horizon

The objective states which aspect of biological performance or fitness a strategy is assumed to improve. We use biological performance and fitness proxy interchangeably for this quantity, because both terms are defined differently among studies and across disciplines. Cumulative growth, survival, reproductive output, and the capacity to invade an established population are examples of different fitness proxies that might be applied at different organizational scales, from individual leaves to whole ecosystems (Dewar, 2010; Schwarz et al., 2025). Comparisons among these objectives make it possible to examine how different hypotheses about biological advantage affect the predicted regulation. Optimality here refers to performance under a stated objective, process model, and set of constraints. Hypotheses about natural selection can motivate the objective, but the resulting trajectory does not establish that organisms, communities, or ecosystems attain it or that it is evolutionarily stable. It also does not by itself imply that organisms anticipate the future, although selection may favor temporal strategies, such as storage and dormancy, that reflect expectations of future conditions (Vallino, 2010; Vallino et al., 2025).

Optimization over time is warranted when the consequences of present activity persist and organisms adjust their strategies on timescales similar to those of the resulting changes in conditions. For example, resource depletion, investment in acquisition capacity, and storage connect present expenditure to later growth or survival. When organisms adjust much faster than the environment changes, instantaneous optimization can be informative, while equilibrium approaches address cases in which strategies change much more slowly than environmental conditions (Schwarz et al., 2025; Brännström et al., 2013; Abs et al., 2025). Instantaneous and equilibrium approaches therefore rely on an assumed separation between the timescales of regulation and of environmental change, for example that enzyme pools are at quasi-steady state (Schwarz et al., 2026). Optimal control does not require this assumption, because the optimization applies to the full dynamic model, and it therefore offers a way to examine when such simplifications are adequate. Where the temporal sequence of costs and benefits is central, the period over which performance is evaluated requires biological justification. The choice of period can change the predicted strategy. In a model of a microbial food web, maximizing entropy production over 2 days favored substrate specialists and fewer trophic levels, whereas maximizing it over 53 days favored generalists and more trophic levels (Vallino et al., 2025). A resource pulse, a growing period, and a sequence of favorable and unfavorable conditions define different opportunities for an investment to support later performance, and the value assigned to biomass or resources remaining at the endpoint also affects that assessment (Schaffer, 1983). The relevant period must also reflect whether the investing organism or lineage retains access to the benefits.

#### BOX 3 | Coordinated belowground C allocation in a coupled plant–soil model

*Problem statement.* Determine the belowground supply of assimilated C and its partitioning between root growth and exudation that maximize cumulative leaf growth under N limitation.

##### Components of the optimal-control problem

*1 Controls.* The controls are belowground C supply *S*(*t*) and the exudation fraction *α*(*t*).

*2 Objective.* Maximize cumulative leaf growth, 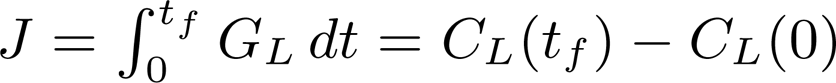, where *C_L_* is leaf C and *G_L_* its growth rate.

*3 Constraints.* At least 20% of net assimilation supports leaf growth, at least 20% of net belowground C supply supports root growth, and 0.1 *≤ α ≤* 0.5. Root N uptake cannot exceed its physiological capacity. All pools are non-negative, mineral N remains at or above 0.01 g N m*^−^*^2^, and microbial C:N remains at or below 20.

*4 Process dynamics.* Net assimilation *A*_net_ is divided between leaf growth and belowground supply. After respiratory losses, *e_R_S* supports the exudation rate *E* and root growth *G_R_*,

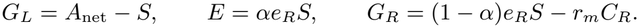

Here *e_R_* is root C-use efficiency, *r_m_* the maintenance coefficient, and *C_R_* root C. Leaf growth, root growth, and exudation each require N in proportion to their C, and the resulting root N uptake cannot exceed a capacity that increases with root size and mineral N availability. Mineral N availability is increased by microbial N mineralization, which exudates support, and depleted by root N uptake. Full plant–microbial–soil balances and flux definitions are given by Chakrawal et al. (2026b).

*5 Time horizon.* The vegetative growing period is fixed at *t_f_* = 120 d, with no prescribed terminal pool sizes.

A community-level objective requires justification when organisms interact, for instance when resource acquisition benefits some organisms while changing the resources available to others (Allison, 2014), or when resource sharing and competition determine whether an organism receives the later benefit of an investment (Allison, 2005; Abs et al., 2020). Competition can also make the advantage of a strategy depend on the strategies present in the community (Allison, 2012), so that questions about the success of competing strategies may require formulations based on invasion fitness or explicit strategic interactions (Schwarz et al., 2025; Metz et al., 1992; Tilman et al., 2020). Schwarz et al. (2026) compared growth-rate maximization without competing strategies with an adaptive dynamics formulation that accounted for invasion by competitors exploiting extracellular enzymes. Both approaches reproduced qualitative trends in biomass-specific potential enzyme activity along a soil organic C gradient, but accounting for competition strongly reduced the predicted investment and microbial biomass, illustrating the sensitivity of specific optimization predictions to their underlying assumptions.

A trajectory optimized for a prescribed environmental sequence can depend on knowledge of future resource supply that organisms do not have. A strategy that responds to current cues under uncertainty expresses a different biological hypothesis (Fischer et al., 2011). Niimi et al. (2026) examined competing microbial phenotypes in a theoretical model with stochastic feast–famine supply and found that supply uncertainty affected their relative success. Soil resource pulses and drying–rewetting sequences are settings in which the frequency, magnitude, and predictability of favorable conditions can influence the return from investment in growth, acquisition, or survival. Stochastic optimal-control formulations and strategies that respond to sensed conditions offer ways to examine these effects, provided that the formulation specifies which environmental cues organisms can respond to and which future conditions remain uncertain.

### 5.2. Using and evaluating optimal solutions

Using optimal-control results in larger soil or Earth system models raises a practical question, because each optimal trajectory is computed for one prescribed sequence of conditions. Two routes can make such results usable in conventional simulations. First, for some models, an optimal solution can be expressed as an analytical equation describing the relationship between the control and the current state. In the microbial-uptake study, this relationship was an uptake law that scaled with the square root of substrate concentration when maintenance respiration was negligible, providing an alternative to prescribed kinetic functions (Manzoni et al., 2023). Second, the optimization can be repeated from updated states as conditions change, so that the strategy depends on the current state rather than on a single trajectory computed in advance (Shang et al., 2020). The irrigation example in Table A.1 illustrates this approach. Third, stochastic optimal control accounts for uncertainty about future conditions, so that the strategy depends on the current state and on the expected variability of future resource supply (Fischer et al., 2011). All three routes retain the performance objective while allowing biological activity to change with resource availability in the simulation. Instantaneous or steady-state maximization of growth rate offers simpler representations that allow analytical solutions and has been used, for instance, to derive optimal microbial enzyme production (Calabrese et al., 2022; Schwarz et al., 2026). We did not examine whether such approaches reproduce the temporal optima considered here, and their agreement would need to be assessed for each problem.

Whether such representations capture biological regulation better than prescribed kinetics is a separate question of evidence. Agreement between numerical and analytical solutions, as demonstrated here, verifies the numerical implementation, but it does not show that organisms follow the predicted strategy. Agreement with decomposition data alone does not distinguish among hypotheses either, because optimal, linear, and Monod-type uptake formulations fitted litter data similarly well (Manzoni et al., 2023), and the ligninolysis model fitted decomposition data as well as a model with time-invariant parameters while requiring fewer parameters (Chakrawal et al., 2024). Because optimal control predicts trajectories, its predictions can be compared directly with time series from incubation or growth experiments (e.g., Bælum et al., 2008; Wirsching et al., 2023), which equilibrium approaches do not represent. Optimality hypotheses are therefore evaluated most informatively by comparing alternative objectives and constraints against time-resolved measurements of resource pools and biological activity, such as enzyme activities, whose ability to distinguish these alternatives depends on the model and on which quantities are measured (Tsiantis et al., 2018; Marschmann et al., 2019).

## 6. Outlook

Soil and plant–soil models are increasingly used to project how decomposition, nutrient cycling, and plant growth will respond to changes in temperature, precipitation, nutrient deposition, management, and land use, often under conditions that differ from those in which their parameters were estimated (Wieder et al., 2015; Abramoff et al., 2022; Harrison et al., 2021). In such models, a time-invariant rate constant or a fixed allocation fraction carries an implicit assumption about biological regulation that the model itself never examines. Eco-evolutionary optimization approaches such as optimal control make exactly that assumption explicit. Instead of prescribing how fast organisms use resources or how they divide them among functions, optimal control allows us to derive these quantities from resource balances, physiological trade-offs, and a stated hypothesis about biological performance. Franklin et al. (2020) argued for a comparable shift in vegetation modeling, in which plastic plant properties are predicted from optimality principles rather than prescribed from measurements. We see the extension of this shift to temporal regulation in soils as the principal opportunity that optimal control offers. Its value does not rest on the claim that organisms behave optimally. It lies in bringing the proposed advantage of regulation into the formulation of the model, where researchers can compare it with alternative explanations and assess it against observations.

Much of this work can begin within existing models. Quantities that current models commonly hold fixed, including C-use efficiency, enzyme investment, ligninolytic oxidation, and belowground C allocation, can be treated as controls while the remaining process equations and parameters are retained. Ligninolytic oxidation and belowground C allocation were treated in this way within process models of litter decomposition and plant–soil interactions (Chakrawal et al., 2024, 2026b). Comparisons between prescribed and optimized versions of the same model do not require current models to be replaced. They show where allowing regulation to vary through time changes the predicted C and nutrient fluxes, and where a fixed parameter remains an adequate summary of the underlying biology.

Three broader questions will determine how far the approach can extend. The first is how optimal solutions can become process representations that larger soil and Earth system models can carry. Analytical relationships between controls and current states derived from optimal solutions (e.g., the uptake law in Section 4.1), optimization repeated from updated states, and stochastic optimal control provide three routes (Section 5.2), and their range of validity across models and environmental conditions remains to be established. The second is how regulation within an organism’s lifetime connects to the ecological interactions and evolutionary changes that shape resource-use strategies. The applications examined here concern ecological optimization of temporal resource use under a specified performance objective. The adaptive dynamics approaches for soil microbial extracellular-enzyme production developed by Abs et al. (2025) and examined alongside other optimization approaches by Schwarz et al. (2026) show how models can account for the success of competing heritable strategies. Connecting these approaches with optimal control would link temporal regulation to selection in environments that organisms themselves modify. Researchers could then examine whether a strategy that favors growth in one ecological setting persists when competitors alter resource availability, share the benefits of investment, or face an uncertain future supply of resources (Section 5.1). The third question concerns evidence. Agreement with decomposition data alone has not distinguished optimality-based formulations from formulations with prescribed kinetics or parameters (Section 5.2). Time-resolved measurements of resource pools and biological activity can constrain candidate strategies (Tsiantis et al., 2018; Marschmann et al., 2019), and optimal-control formulations allow researchers to ask which performance hypotheses can be distinguished at all with the measurements available in soil studies.

Progress on these questions depends on formulations that researchers can share, inspect, and modify. We offer eco_opt as an open-source tool for this purpose, which researchers can use, adapt, and extend within their own modeling work. Its documented examples provide starting points for problems involving linked developmental periods, cumulative investment limits, environmental variation, and repeated optimization from updated states (Table A.1). A future extension could support formulations that couple optimal control with adaptive dynamics. We welcome contributions of additional process models, worked examples, and computational extensions. A shared collection of executable formulations would allow researchers to examine how different representations of physiology and resource interactions lead to different predictions, and to carry those comparisons across systems and research groups. For researchers who use AI coding agents, the repository also provides an agent skill that guides the formulation and solution of optimal-control problems with eco_opt. The skill connects researcher-specified equations, objectives, and constraints to executable code and identifies the assumptions and numerical checks that require attention, while scientific interpretation remains the responsibility of the researcher.

These questions share a common aim, which is to explain biological regulation in soils as well as to describe its outcomes. Franklin et al. (2020) recalled the term “despairing empiricism” for the view that models will always require large numbers of parameters measured directly rather than predicted from underlying principles. Soil biogeochemical models face a related challenge as microbial and plant–soil processes are added, because each added process introduces rates and allocation parameters that must be estimated. Optimality hypotheses offer one way to derive some of these quantities from stated trade-offs, and optimal control extends that possibility to regulation that unfolds through time. The reward would be biological representations that researchers can interpret, compare, and test across environmental conditions. The central question for soil models would then extend from how fast organisms process organic matter and nutrients to why their regulation takes the form it does, and how that form would change when temperature, moisture, nutrient supply, or land use alters the trade-offs that shape it.

## Data and code availability

No new experimental data were collected. The numerical illustrations use published process models cited in Section 4. Their model implementations and figure scripts are available in the scripts/manuscript directory of the eco_opt repository. The source code for eco_opt version 0.1 is available under the BSD 2-Clause license at https://github.com/EMSL-Computing/eco_opt, and the documentation and worked examples are available at https://emsl-computing.github.io/eco_opt/.

## Acknowledgments

This research was supported by the computing facility at the Environmental Molecular Sciences Laboratory, a DOE Office of Science User Facility sponsored by the Biological and Environmental Research program under Contract No. DE-AC05-76RL01830. TC acknowledges funding from the University of Nottingham (Nottingham Research Fellowship). ES acknowledges funding from Schmidt Sciences, LLC (project CALIPSO).

## Declaration of generative AI and AI-assisted technologies in the manuscript preparation process

During preparation of this manuscript, the authors used Claude (Anthropic) for assistance with grammatical edits, L^A^T_E_X formatting, assistance in packaging eco_opt as a pip-installable Python package and preparation of online documentation. AI tools were not used to generate, analyze, interpret, or modify numerical results, tables, scientific figures, or the reference list. The authors take responsibility for the scientific content, source attribution, and final manuscript.

## CRediT authorship contribution statement

AC: Conceptualization (software design), Methodology, Software, Validation, Visualization, Writing (original draft). VL: Conceptualization (software design), Writing (review & editing). ES, MKM, and TC: Writing (review & editing).

## Appendix A.

**Table 1:** The first four rows refer to the published applications revisited in this article. Other rows illustrate additional formulations using model examples distributed with the package. Example names in eco_opt are given below each application.

| **Scientific question** | **Formulation supported** | **Illustrative application** |
|---|---|---|
| Which rate of use of a finite resource is optimal, and when does use end? | Adjustable uptake with free final time and resource exhaustion | Microbial uptake until substrate exhaustion (Fig. 2)<br>microbial_growth |
| When does a costly investment become advantageous, and how does it vary? | A control trajectory over a fixed period | Ligninolytic activity during litter decomposition (Fig. 3)<br>opt_lignin |
| How do investment costs alter the optimal strategy? | Repeated optimization across parameter values | Ligninolytic activity across costs of oxidation (Fig. 3f)<br>opt_lignin |
| Which division of resources among competing functions is optimal under physiological limits? | Multiple controls and path constraints | Root C supply and its division between root growth and exudation (Fig. 4)<br>root_opt |
| How does a cumulative investment limit affect a strategy? | An integral constraint on total expenditure (Bintz and Lenhart, 2020) | Fixed cumulative control effort (numerical illustration)<br>iso_constraint |
| When is it optimal to shift allocation between developmental stages? | Linked phases with an adjustable transition time and state continuity | Allocation between vegetative and reproductive growth<br>multiphase_cohen |
| How does optimal activity respond to a prescribed changing environment? | Time-dependent environmental forcing in the process equations | Greenhouse heating under changing light and outside temperature<br>greenhouse |
| How can a strategy be updated when conditions depart from those assumed? | Repeated optimization from updated states | Irrigation adjusted to changes in soil-water storage<br>irrigation_bucket |

**Table 2:** Symbols used in Section 2 and Boxes 1–3. Units in the general formulation depend on the problem. Units in Box 1 are those of the source study (Manzoni et al., 2023).

| **Symbol** | **Description** | **Units** |
|---|---|---|
| **General formulation (Section 2)** |  |  |
| *t*, *t*<sub>0</sub>, *t*<sub>*f*</sub> | Time, initial time, and final time | – |
| ***x***, ***x***<sub>0</sub> | State vector and initial states | – |
| ***u*** | Control vector | – |
| ***p*** | Vector of fixed model parameters | – |
| ***f*** | Process rate equations, ***ẋ*** = ***f***(***x***, ***u***, ***p***, *t*) | – |
| *J* | Objective functional | – |
| *L*, *M* | Accumulated rate and final-time term of *J* | – |
| *U* | Admissible control set | – |
| ***g*** | Path constraints | – |
| *H* | Hamiltonian | – |
| ***λ*** | Costates (shadow prices) | – |
| **Box 1: microbial uptake of a finite substrate pulse** |  |  |
| *u* | Substrate uptake rate (control) | g C y<sup>−1</sup> |
| *C*, *C*<sub>0</sub> | Substrate C and its initial amount | g C |
| *G*(*u*) | Microbial growth rate | g C y<sup>−1</sup> |
| *e*<sub>max</sub> | Maximum C-use efficiency | – |
| *β* | Half-saturation constant | g C y<sup>−1</sup> |
| *r* | Uptake rate required for maintenance | g C y<sup>−1</sup> |
| *γ* | Loss rate constant of substrate | y<sup>−1</sup> |
| *μ* | Fraction of growth recycled to substrate as necromass | – |
| *B* | Microbial biomass | g C |
| *t*<sub>*f*</sub> | Final time (free) | y |
| *λ*<sub>*C*</sub> | Substrate shadow price | – |
| **Box 2: ligninolytic oxidation of decomposing litter** |  |  |
| *v*<sub>*O*</sub>, *v*<sub>*O*,max</sub> | Ligninolytic oxidation rate (control) and its upper bound | d<sup>−1</sup> |
| *C*<sub>*H*</sub>, *C*<sub>*O*</sub> | Non-aromatic and aromatic litter C | g C |
| *l* | Aromatic fraction of litter C | – |
| *p*(*l*) | Accessibility of non-aromatic C | – |
| *a* | Parameter setting the strength of protection | – |
| *v*<sub>*H*</sub> | Hydrolytic rate constant | d<sup>−1</sup> |
| *G* | Microbial growth rate | g C d<sup>−1</sup> |
| *e*<sub>max</sub> | Maximum C-use efficiency | – |
| *r*<sub>*O*</sub> | Cost of ligninolysis | d |
| *μ*<sub>*O*</sub> | Fraction of growth returned to aromatic C as necromass | – |
| *t*<sub>*f*</sub> | Decomposition period (fixed) | d |
| *λ*<sub>*H*</sub>, *λ*<sub>*O*</sub> | Shadow prices of non-aromatic and aromatic C | g C (g C)<sup>−1</sup> |
| *τ* | Lag before ligninolytic activity | d |
| **Box 3: belowground C allocation** |  |  |
| *S* | Belowground C supply (control) | g C m<sup>−2</sup> d<sup>−1</sup> |
| *α* | Exudation fraction (control) | – |
| *A*<sub>net</sub> | Net assimilation | g C m<sup>−2</sup> d<sup>−1</sup> |
| *G*<sub>*L*</sub>, *G*<sub>*R*</sub> | Leaf and root growth rates | g C m<sup>−2</sup> d<sup>−1</sup> |
| *E* | Exudation rate | g C m<sup>−2</sup> d<sup>−1</sup> |
| *C*<sub>*L*</sub>, *C*<sub>*R*</sub> | Leaf and root C | g C m<sup>−2</sup> |
| *e*<sub>*R*</sub> | Root C-use efficiency | – |
| *r*<sub>*m*</sub> | Maintenance coefficient | d<sup>−1</sup> |
| *t*<sub>*f*</sub> | Vegetative growing period (fixed) | d |

